# Pleiotropic coupling governs evolutionary retention across the human dark genome

**DOI:** 10.64898/2026.12.02.770834

**Authors:** Sudhakaran Prabakaran

## Abstract

In mammals with small effective population sizes, conditionally expressed genomic elements face a severe evolutionary constraint: sequences used only intermittently during stress, development, or immune responses should be erased by genetic drift before selection can act on them. Using human noncanonical open reading frames (nORFs) as a genome-wide testbed, we combine population-genetic diffusion theory and 12,000 forward Wright–Fisher simulations with analyses of all 28,531 public GENCODE Ribo-seq nORFs (corroborated in a 271,000-element union atlas), 5.83 million AlphaGenome variant-effect predictions, 76,215 gnomAD v4.1 whole genomes, and deduplicated ClinVar records. We show that two general mechanisms—multi-generation selective episodes and pleiotropic overlap with constitutively constrained host-RNA features (splice junctions, transcription-factor footprints, and untranslated regions)—shift conditionally active sequences off the genetic-drift ceiling onto a mutational-erasure timescale spanning hundreds of thousands of years. We also show across *Drosophila* and human cohorts why acute differential-expression fold-change inverts evolutionary constraint, whereas cell-state occupancy restores the positive gradient. Across strictly non-coding human nORFs versus matched controls, high-impact regulatory variants rise from 22.5% to 79.7% with coupling, primate conservation increases, and ClinVar pathogenic variants are enriched fivefold, establishing a general principle for evolutionary retention and non-coding variant prioritization in small-*N*_*e*_ genomes.

## Introduction

How the non-coding genome reconciles rapid evolutionary turnover with long-term functional preservation remains an open question in human and evolutionary genetics.^1–6^ Comparative transcriptomics and phylostratigraphy show that non-coding RNAs serve as a high-turnover source of nascent sequences in which proto-genes arise *de novo*, diverge across adaptive radiations and developmental stages, and frequently decay.^4,7–11^ At the same time, ribosome profiling, quantitative mass spectrometry, immunopeptidomics, and CRISPR perturbation screens have revealed thousands of translated noncanonical open reading frames (nORFs) across the human genome. These catalogs span early non-coding peptide discoveries^5^ and curated disease-variant resources^12^ through GENCODE Phase 2,^13^ the TransCODE Consortium consensus annotation of human microproteins and peptideins,^14^ FuncPEP v2.0,^15^ MicroProteinDB,^16^ OpenProt 2.0,^17^ IEAtlas,^18^ SPENCER,^19^ and MetamORF.^20^ Located in long non-coding RNAs (`lncRNAs`), 5′ and 3′ untranslated regions (`uORF`s and `dORF`s), human accelerated regions and transposable elements,^21^ and overlapping reading frames (`intORFs`, `uoORFs`, `doORFs`), many of these nORFs encode functional microproteins or cis-regulatory elements deployed intermittently during stress, development, neuropsychiatric and pan-cancer disease states, or immune responses.^6,21–23^

For human genetics, this duality poses a quantitative puzzle. When an isolated sequence of coding length *l* and inactivating target fraction *k* is deployed once every *T* generations (*f* = 1*/T*) with selective advantage 1 + *s* per active generation,^24,25^ one-locus Wright–Fisher diffusion theory^1,2,26^ and mutation–selection balance imply that purifying selection maintains the intact reading frame only below a recurrence ceiling set by the tighter of a finite-*N*_*e*_ genetic drift limit and a deterministic mutational-erasure limit (Methods and Note S1, Lemma 1):

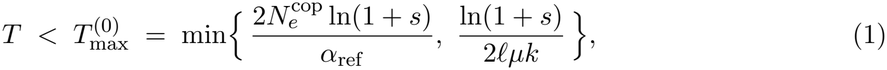

where 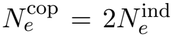 is the effective number of gene copies, *µ* is the per-site mutation rate, and *α*_ref_ is the reference diffusion parameter defining the onset of effective neutrality (conventionally *α*_ref_ = 1, where Kimura’s relative fixation rate equals *ω*(1) = (*e* −1)^−1^ ≈0.5820). At the 3*/U* (*U* = *lµk*) survival horizon, diffusion scale-invariance predicts a 50%-retention ratio of 1*/α*_50_ = 0.4078 (*α*_50_ = 2.4521), closely matched by forward Wright–Fisher simulations at 0.400 ± 0.004 (Methods). Under recent linkage-disequilibrium human effective population size (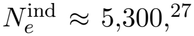, ^27^ *µ* = 1.2 × 10^−8^,^28^ generation interval 26.9 yr,^29^ median nORF length *l* = 63 nt, *k* = 0.3, and *α*_ref_ = 1), the unanchored drift limit (210.9 generations) binds 104.0-fold tighter than the mutational-erasure limit (21,936.4 generations). An isolated locus with *s* = 1% and single-generation deployment (*D* = 1) is therefore restricted to 210.9 uncalibrated or 84.4 calibrated generations (5.67 kyr uncalibrated; 2.27 kyr calibrated). Even across long-term coalescent human 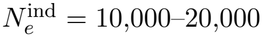, genetic drift binds 55.1-fold to 27.6-fold tighter than mutational erasure (4.28–8.57 kyr calibrated; Table 1). Under single-generation deployment (*D* = 1), surviving 41 kyr or 100 kyr of dormancy without regulatory overlap would require *s* = 0.075–0.192 (uncalibrated) or *s* = 0.197–0.550 (calibrated) at 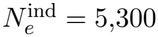, and *s* = 0.039–0.097 (uncalibrated) or *s* = 0.100–0.262 (calibrated) at 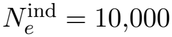.

**Table 1.**
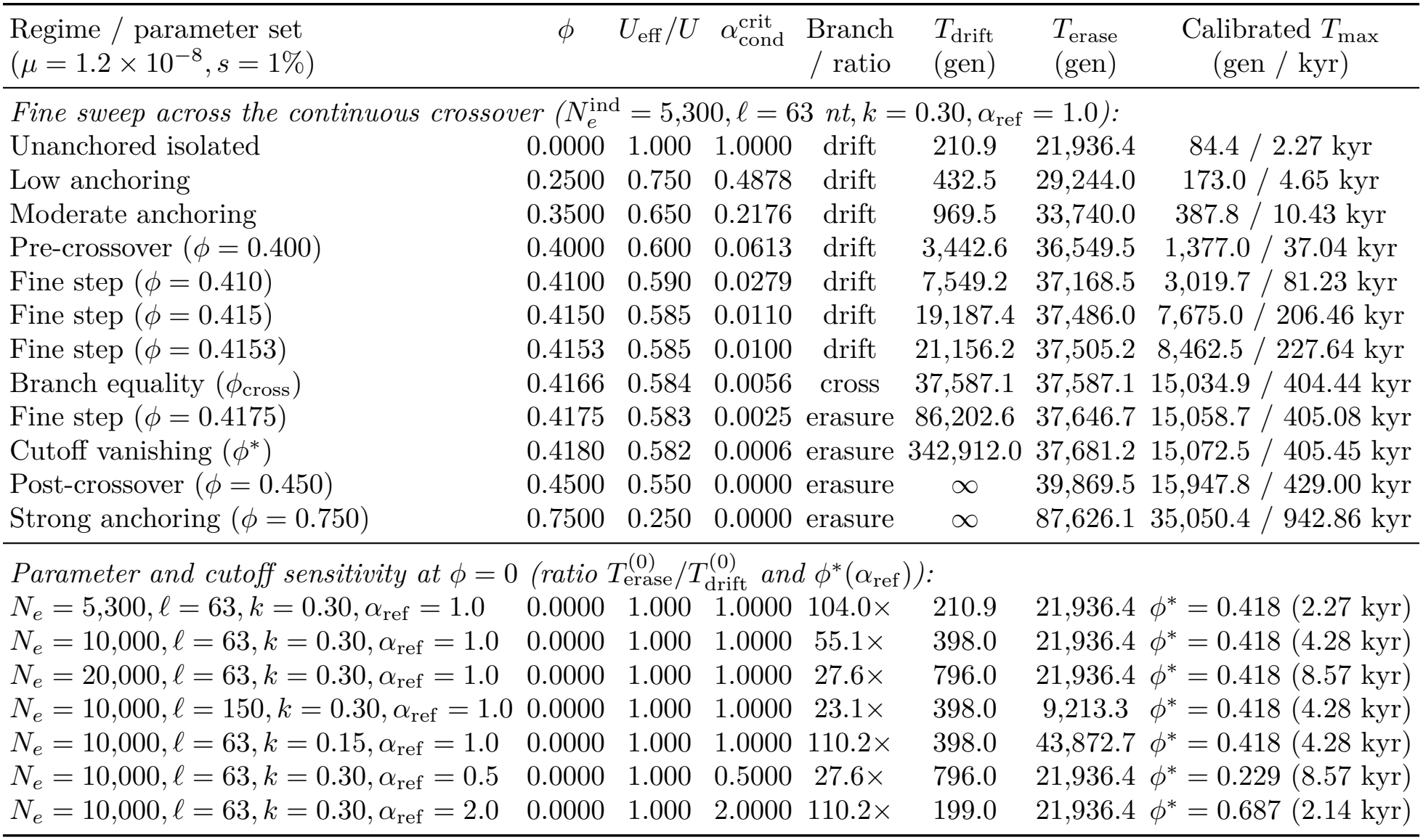
Continuous regime crossover of *T*_max_(*ϕ*) and parameter sensitivity across 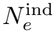, *l, k*, and *α*_ref_. Top: fine sweep across *ϕ* ∈ [0, 0.75] at baseline human parameters (*N*_*e*_^ind^ = 5,300, *µ* = 1.2 × 10^*−*8^, *l* = 63 nt, *k* = 0.3, *s* = 0.01, *α*_host_ = 10.0, *α*_ref_ = 1.0), showing continuous branch intersection at *ϕ*_cross_ = 0.4166 (0.41658) and reference neutrality crossing at *ϕ*^∗^ = (*e* − 2)*/*(*e* − 1) ≈ 0.4180. Bottom: sensitivity across coalescent human 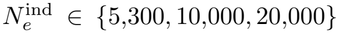, ORF length *l* ∈ {63, 150} nt, target fraction *k* ∈ {0.15, 0.30}, and neutrality cutoff *α*_ref_ ∈ {0.5, 1.0, 2.0}.

| Regime / parameter set<br>(*μ* = 1.2 × 10<sup>−8</sup>, *s* = 1%) | *ϕ* | *U*<sub>eff</sub>/*U* | *α*<sub>cond</sub><sup>crit</sup> | Branch<br>/ ratio | *T*<sub>drift</sub><br>(gen) | *T*<sub>erase</sub><br>(gen) | Calibrated *T*<sub>max</sub><br>(gen / kyr) |
|---|---|---|---|---|---|---|---|
| *Fine sweep across the continuous crossover (N<sub>e</sub><sup>ind</sup> = 5,300, ℓ = 63 nt, k = 0.30, α<sub>ref</sub> = 1.0):* |  |  |  |  |  |  |  |
| Unanchored isolated | 0.0000 | 1.000 | 1.0000 | drift | 210.9 | 21,936.4 | 84.4 / 2.27 kyr |
| Low anchoring | 0.2500 | 0.750 | 0.4878 | drift | 432.5 | 29,244.0 | 173.0 / 4.65 kyr |
| Moderate anchoring | 0.3500 | 0.650 | 0.2176 | drift | 969.5 | 33,740.0 | 387.8 / 10.43 kyr |
| Pre-crossover (*ϕ* = 0.400) | 0.4000 | 0.600 | 0.0613 | drift | 3,442.6 | 36,549.5 | 1,377.0 / 37.04 kyr |
| Fine step (*ϕ* = 0.410) | 0.4100 | 0.590 | 0.0279 | drift | 7,549.2 | 37,168.5 | 3,019.7 / 81.23 kyr |
| Fine step (*ϕ* = 0.415) | 0.4150 | 0.585 | 0.0110 | drift | 19,187.4 | 37,486.0 | 7,675.0 / 206.46 kyr |
| Fine step (*ϕ* = 0.4153) | 0.4153 | 0.585 | 0.0100 | drift | 21,156.2 | 37,505.2 | 8,462.5 / 227.64 kyr |
| Branch equality (*ϕ*<sub>cross</sub>) | 0.4166 | 0.584 | 0.0056 | cross | 37,587.1 | 37,587.1 | 15,034.9 / 404.44 kyr |
| Fine step (*ϕ* = 0.4175) | 0.4175 | 0.583 | 0.0025 | erasure | 86,202.6 | 37,646.7 | 15,058.7 / 405.08 kyr |
| Cutoff vanishing (*ϕ*<sup>\*</sup>) | 0.4180 | 0.582 | 0.0006 | erasure | 342,912.0 | 37,681.2 | 15,072.5 / 405.45 kyr |
| Post-crossover (*ϕ* = 0.450) | 0.4500 | 0.550 | 0.0000 | erasure | ∞ | 39,869.5 | 15,947.8 / 429.00 kyr |
| Strong anchoring (*ϕ* = 0.750) | 0.7500 | 0.250 | 0.0000 | erasure | ∞ | 87,626.1 | 35,050.4 / 942.86 kyr |
| *Parameter and cutoff sensitivity at ϕ = 0 (ratio T<sub>erase</sub><sup>(0)</sup>/T<sub>drift</sub><sup>(0)</sup> and ϕ<sup>\*</sup>(α<sub>ref</sub>)):* |  |  |  |  |  |  |  |
| *N<sub>e</sub>* = 5,300, *ℓ* = 63, *k* = 0.30, *α*<sub>ref</sub> = 1.0 | 0.0000 | 1.000 | 1.0000 | 104.0× | 210.9 | 21,936.4 | *ϕ*<sup>\*</sup> = 0.418 (2.27 kyr) |
| *N<sub>e</sub>* = 10,000, *ℓ* = 63, *k* = 0.30, *α*<sub>ref</sub> = 1.0 | 0.0000 | 1.000 | 1.0000 | 55.1× | 398.0 | 21,936.4 | *ϕ*<sup>\*</sup> = 0.418 (4.28 kyr) |
| *N<sub>e</sub>* = 20,000, *ℓ* = 63, *k* = 0.30, *α*<sub>ref</sub> = 1.0 | 0.0000 | 1.000 | 1.0000 | 27.6× | 796.0 | 21,936.4 | *ϕ*<sup>\*</sup> = 0.418 (8.57 kyr) |
| *N<sub>e</sub>* = 10,000, *ℓ* = 150, *k* = 0.30, *α*<sub>ref</sub> = 1.0 | 0.0000 | 1.000 | 1.0000 | 23.1× | 398.0 | 9,213.3 | *ϕ*<sup>\*</sup> = 0.418 (4.28 kyr) |
| *N<sub>e</sub>* = 10,000, *ℓ* = 63, *k* = 0.15, *α*<sub>ref</sub> = 1.0 | 0.0000 | 1.000 | 1.0000 | 110.2× | 398.0 | 43,872.7 | *ϕ*<sup>\*</sup> = 0.418 (4.28 kyr) |
| *N<sub>e</sub>* = 10,000, *ℓ* = 63, *k* = 0.30, *α*<sub>ref</sub> = 0.5 | 0.0000 | 1.000 | 0.5000 | 27.6× | 796.0 | 21,936.4 | *ϕ*<sup>\*</sup> = 0.229 (8.57 kyr) |
| *N<sub>e</sub>* = 10,000, *ℓ* = 63, *k* = 0.30, *α*<sub>ref</sub> = 2.0 | 0.0000 | 1.000 | 2.0000 | 110.2× | 199.0 | 21,936.4 | *ϕ*<sup>\*</sup> = 0.687 (2.14 kyr) |

In this study, we show that two general population-genetic mechanisms govern evolutionary retention of conditionally active sequences in small-*N*_*e*_ genomes: pleiotropic coupling of an element’s mutational target to constitutively constrained host-RNA regulatory features (Note S1, Theorem 1) and multi-generation selective episodes with *D* > 1 (Note S1, Theorem 2). Using the human noncanonical translatome as a genome-wide system, we test these predictions across all 28,531 public GENCODE Ribo-seq nORFs (corroborated in an extended 271,000-nORF human atlas), 5.83 million AlphaGenome variant-effect predictions, 76,215 whole human genomes in `gnomAD v4.1`, and deduplicated NCBI ClinVar pathogenic variants.

## Results

### Continuous crossover from genetic drift to mutation erasure

Noncanonical ORFs in human transcripts rarely evolve in isolation. Instead, they sit within host RNAs whose splicing, structure, localization, or basal regulation is subject to ongoing purifying selection. Suppose a fraction *ϕ* ∈ [0, 1] of the mutations that inactivate a conditional nORF also disrupt a constitutively selected host-RNA feature (such as splice-site consensus flanks, exonic splicing enhancers, RNA structural motifs, transcription-factor or RNA-binding-protein (TF/RBP) footprints, or overlapping coding sequence), experiencing constitutive purifying selection 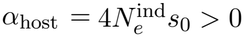 in every generation. The remaining fraction 1 − *ϕ* affect only the conditional peptide or regulatory function and experience time-averaged selection 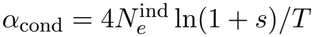.

Splitting the inactivating mutation rate *U* = *lµk* into conditional-only ((1 − *ϕ*)*U*) and pleiotropically coupled (*ϕU*) Poisson streams under Kimura’s fixation kernel *ω*(*α*) = *α/*(*e*^*α*^ − 1)^26^ gives the aggregate relative fixation flux across all ORF-inactivating sites (Methods and Note S1, Theorem 1):

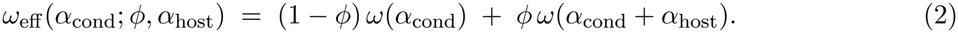

Under a conventional reference neutrality flux *ω*(*α*_ref_) (where *α*_ref_ = 1 gives *ω*(1) = (*e* − 1)^−1^ ≈0.5820), the dormant fixation flux *ω*_eff_ (0) = 1 − *ϕ*[1 − *ω*(*α*_host_)] drops below *ω*(*α*_ref_) once *ϕ* exceeds

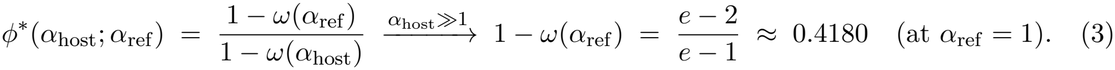

Two properties of equation (3) distinguish this behavior from a sharp phase transition. First, *ϕ*^∗^ marks the crossing of a conventional neutrality benchmark rather than a physical discontinuity: choosing *α*_ref_ = 0.5 (*ω*(0.5) ≈0.7708) gives *ϕ*^∗^ ≈0.2292, whereas *α*_ref_ = 2.0 (*ω*(2.0) ≈0.3130) gives *ϕ*^∗^ ≈0.6870 (Figure 1b and Table 1). Second, while the *ϕU* coupled sites are constitutively purged by host selection (*α*_host_ ≫1), the remaining (1 − *ϕ*)*U* uncoupled conditional sites remain neutral during dormancy and accumulate inactivating mutations at rate *U*_eff_ = *U* [1 − *ϕ*(1 − *ω*(*α*_host_))] ≈(1 − *ϕ*)*U*. Thus, an ORF that is never deployed (*s* = 0 or *T*→ ∞) still decays at its uncoupled sites; increasing *ϕ* raises the finite-*N*_*e*_ drift limit in

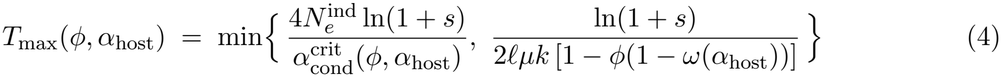

continuously until it meets the mutational-erasure limit 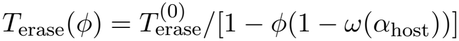.

**Figure 1.**
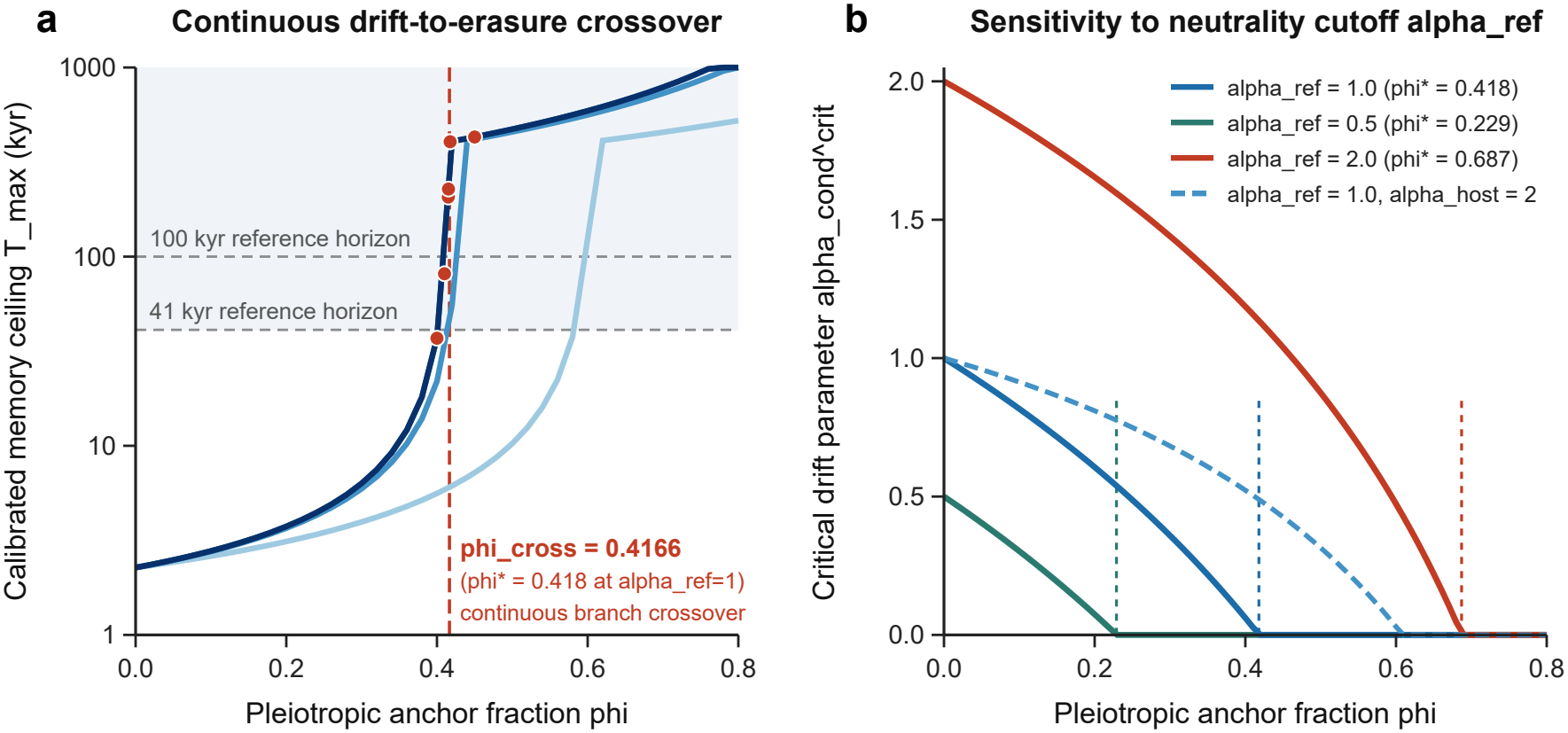
Continuous drift-to-erasure regime crossover and sensitivity to the neutrality reference cutoff *α*_ref_. **a**, Calibrated maximum recurrence interval *T*_max_(*ϕ*) (in kyr, log_10_ scale) for a conditionally expressed human ORF (*l* = 63 nt, *s* = 1%, 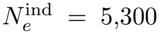) as a function of coupled target fraction *ϕ* across basal host selection strengths *α*_host_ ∈ {2, 5, 10, 25}. Red circles plot fine-grid evaluations across *ϕ* ∈ [0.400, 0.450] (Table 1), showing the smooth intersection at *ϕ*_cross_ = 0.4166 (0.41658) between genetic drift and mutational erasure. **b**, Sensitivity of 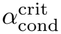 (*ϕ*) to the conventional neutrality cutoff *α*_ref_ ∈ {0.5, 1.0, 2.0}, shifting *ϕ*^∗^(*α*_ref_) ∈ {0.229, 0.418, 0.687} without introducing discontinuity.

Fine-grid evaluation across *ϕ* ∈ [0.400, 0.450] confirms smooth continuity throughout (Figure 1a and Table 1). As *ϕ* increases across 0.400 → 0.410 → 0.415 → 0.4153 → 0.4166 → 0.4175 → 0.4180 → 0.450, 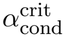 declines smoothly (0.0613 → 0.0279 → 0.0110 → 0.0100 → 0.0056 →0.0025 →0.0006 →0), and the two branches of equation (4) intersect continuously at *ϕ*_cross_ = 0.4166 (0.41658, where *T*_drift_ = *T*_erase_ = 37,587.1 gen uncalibrated, or 404.44 kyr calibrated). Over this same interval, calibrated *T*_max_ rises smoothly from 37.04 kyr (*ϕ* = 0.400) to 81.23 kyr (*ϕ* = 0.410), 206.46 kyr (*ϕ* = 0.415), 404.44 kyr (*ϕ*_cross_ = 0.4166), and 429.00 kyr (*ϕ* = 0.450). Between *ϕ* = 0 and *ϕ* = 0.45, the mutational-erasure limit itself changes by only 1*/*(1 − *ϕ*) = 1.82 × (21,936 → 39,870 generations); the large expansion in *T*_max_ (84.4 → 15,948 calibrated generations) comes from moving retention off the *N*_*e*_-limited genetic drift branch onto the mutational-erasure branch.

### Multigeneration selection bouts and expression buffering

Single-generation deployment (*D* = 1) in equation (1) is a conservative lower bound: environmental, developmental, or infectious selective pressures typically act across multi-generation episodes of mean duration *D >* 1 generations separated by dormancy intervals of mean length *T*_off_ generations. Averaging the two-state environmental process over cycles of mean length *D* + *T*_off_ (Methods and Note S1, Theorem 2) yields the effective selection parameter and dormancy limit

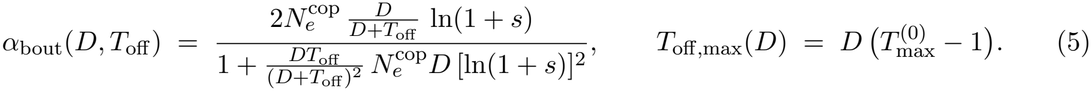

Before mutational saturation is reached, tolerable dormancy scales linearly with episode length *D* across both recent 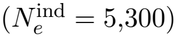 and long-term coalescent 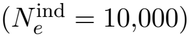 human effective population sizes (Figure 2). Forward Wright–Fisher simulations across 12,000 independent populations (*D* ∈ {1, 10, 50, 150, 400}) confirm equation (5): at 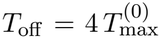, where a single-generation locus (*D* = 1) drops to 10.0% retention, a 10-generation episode restores retention to 72.7% and a 50-generation episode restores retention to 97.3%. Thus, an unanchored human locus deployed across 10–25-generation selective episodes (~ 270–670 yr) at 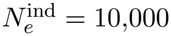 can persist across 40–100 kyr dormancy intervals at modest selection (*s* = 1%; Figure 2b).

**Figure 2.**
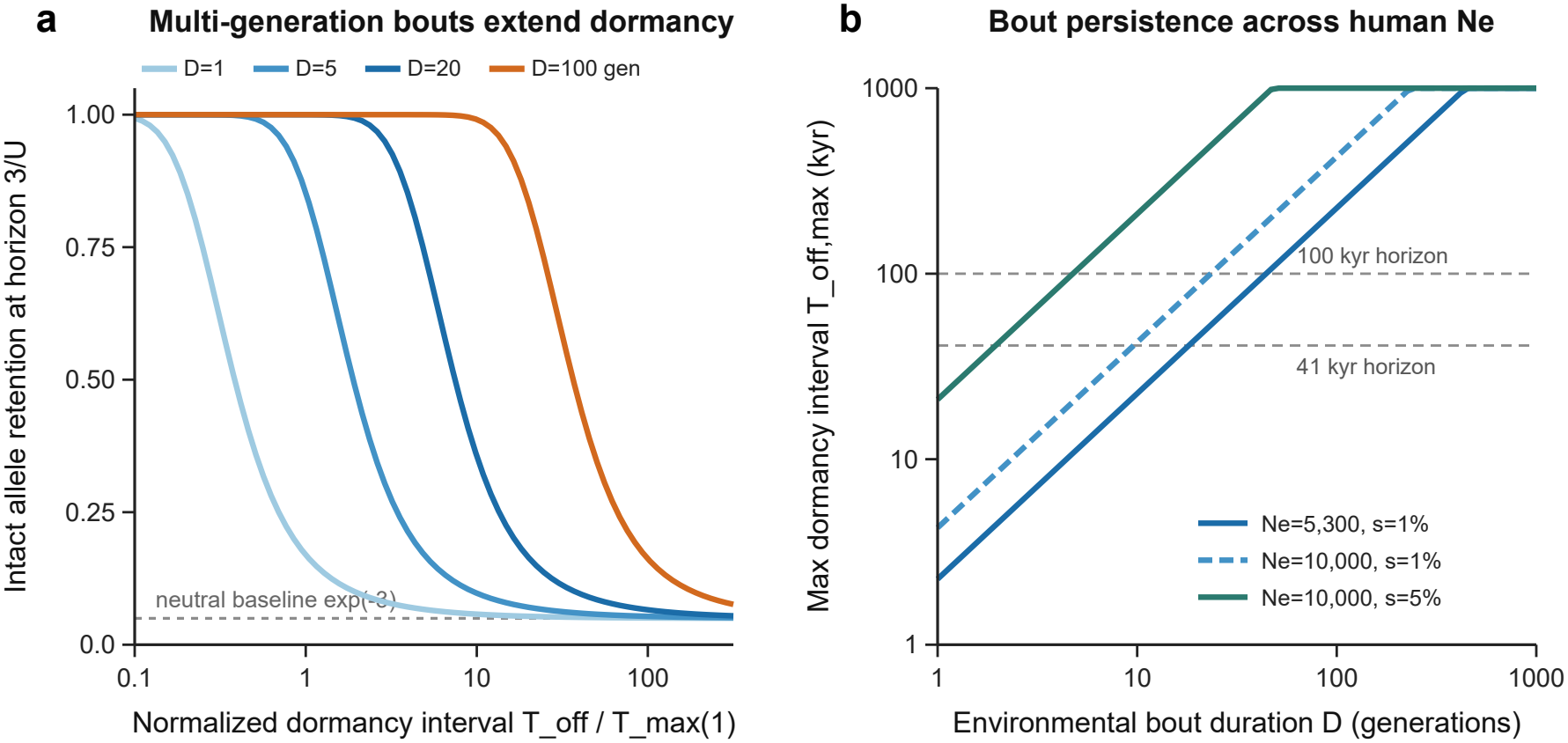
Multi-generation selective episodes extend tolerable dormancy linearly with episode duration *D* across human *N*_*e*_. **a**, Intact allele retention at horizon 3*/U* against normalized dormancy interval *T*_off_ */T*_max_(1) across episode durations *D* ∈ {1, 5, 20, 100} generations (equation (5), verified across 12,000 forward Wright–Fisher simulations). **b**, Calibrated maximum dormancy interval *T*_off,max_(*D*) (kyr) versus episode duration *D* for recent linkage-disequilibrium *N*_*e*_^ind^ = 5,300 (*s* = 1%) and long-term coalescent 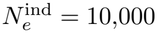 (*s* = 1% and *s* = 5%).

We next evaluated why stratifying genes by acute differential-expression fold-change frequency (*f*_DE_, the fraction of perturbation contrasts with |log_2_ FC| *> τ* or condition-restricted inducible peaks) can invert empirical evolutionary constraint relative to state-occupancy breadth (*f*_occ_, the fraction of tissues or cell types in which a locus is active; Note S1, Theorem 3). Because constitutively essential genes (*f* → 1) buffer acute transcriptional fluctuations, fold-change responsiveness follows

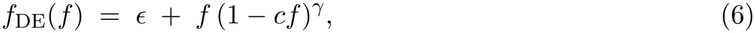

which peaks at intermediate stress-reactive frequencies *f*_peak_ = [*c*(1 + *γ*)]^−1^ *<* 1 and declines as *f* → 1, grouping buffered constitutive genes (high constraint, low *f*_DE_) below stress-inducible genes (lower constraint, high *f*_DE_). Empirical analyses across both *Drosophila* and human Ribo-seq ORFs confirm this inversion and show that state occupancy resolves it (Figure 3). Across *n* = 3,734 *Drosophila melanogaster* protein-coding loci scored across 84 Expression Atlas perturbation contrasts, excess phyloP124way^30^ over matched neutral controls declines monotonically across deciles of log_10_ *f*_DE_ from 2.36 ± 0.22 to 0.99 ± 0.24 (Spearman *ρ* = −0.227, *P* = 5 × 10^−45^; Figure 3a). In contrast, across *n* = 17,201 human Ribo-seq ORFs in 7,380 host genes stratified by tissue and cell-type state occupancy log_10_ *f*_occ_, excess `phyloP100way` rises across all 10 deciles from 0.25 ± 0.08 to 1.46 ± 0.13 (host-gene-bootstrapped 95% confidence intervals (CIs); Figure 3b). Scoring both metrics on the exact same *n* = 18,030 active non-coding human GENCODE Ribo-seq ORFs (≥ 3 ENCODE ChIP-seq peaks^31^) reproduces this sign flip within a single human cohort: cell-type occupancy breadth *f*_occ_ yields a positive conservation gradient (26.2% to 30.5% `phastCons100way`;^32^ *ρ* = +0.053, *P* = 8 × 10^−13^), whereas condition-restricted inducible peak fraction *f*_DE_ (≤ 3 ENCODE experiments) inverts the slope from 30.6% in Decile 1 to 26.3% in Decile 10 (*ρ* = −0.027, *P* = 2.6 × 10^−4^; Figure 3b).

**Figure 3.**
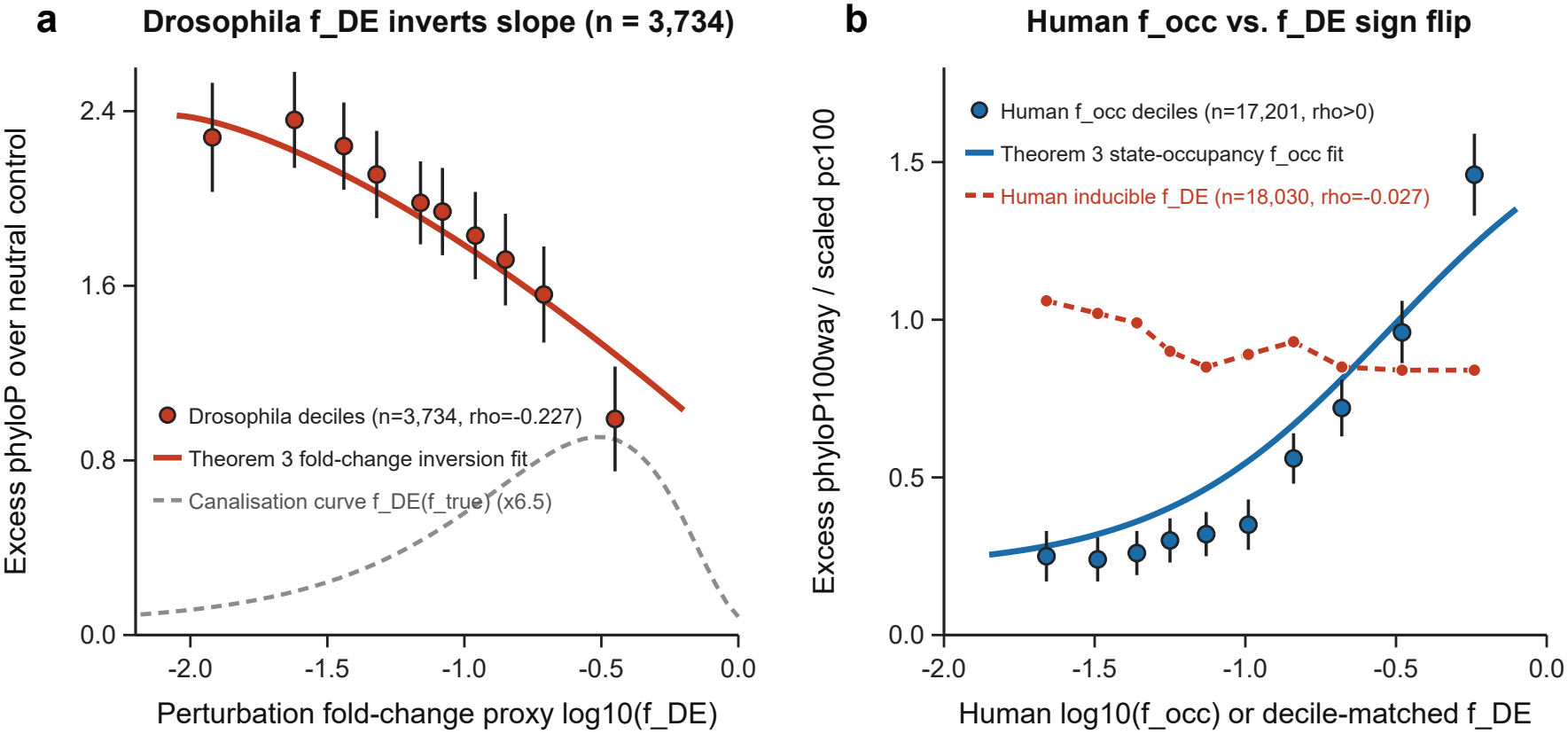
Deconvolution of expression-buffering slope inversion across *Drosophila* (*n* = 3,734) and human Ribo-seq ORFs (*n* = 17,201 and *n* = 18,030). **a**, Decile means and 95% CIs of excess `phyloP124way` over matched neutral controls across *n* = 3,734 *Drosophila melanogaster* loci stratified by perturbation fold-change frequency log_10_ *f*_DE_ across 84 Expression Atlas contrasts (*ρ* = − 0.227, *P* = 5 × 10^*−*45^), overlaid with equation (6) (Note S1, Theorem 3). **b**, Decile means and host-gene-bootstrapped 95% CIs of excess `phyloP100way` across *n* = 17,201 human Ribo-seq ORFs in 7,380 host genes stratified by state-occupancy breadth log_10_ *f*_occ_ (blue circles and solid curve), alongside the within-human sign flip across *n* = 18,030 active human GENCODE Ribo-seq ORFs stratified by condition-restricted inducible peak fraction *f*_DE_ (*ρ* = − 0.027, *P* = 2.6 × 10^*−*4^, red dashed curve; versus *ρ* = +0.053, *P* = 8 × 10^*−*13^ for *f*_occ_ on the same ORFs).

### Continuous regulatory gradient across 28,531 human nORFs

We conducted all primary human genetic analyses on the 28,531 publicly available GENCODE Ribo-seq `nORFs` (17,832 connected host transcript clusters^13,14^) and used the 248,069-ORF norfDB resource^6,12,21,22^ for independent architectural corroboration (271,000 unique nORFs across 75,873 union transcript clusters: 22,931 unique to GENCODE, 242,469 unique to `norfDB`, and 5,600 shared identically; Table S4).

To prevent confounding by canonical protein-coding exons, we partitioned all 28,531 GENCODE nORFs prior to testing into (i) 23,475 strictly non-coding GENCODE nORFs (14,370 host clusters; 82.3%) with zero exonic overlap with any canonical coding sequence (5,286 pure `lncRNA` ORFs, 1,598 processed-transcript/pseudogene PT ORFs, 15,089 5′-UTR `uORFs`, 1,492 3′-UTR `dORFs`, and 10 non-coding orphan ORFs), and (ii) 4,902 canonical-CDS-overlapping dual-coding ORFs (2,542 `intORFs`, 2,128 `uoORFs`, and 232 `doORFs` across 4,050 clusters), held out as a positive control (plus 154 unannotated phase-1 peptide entries).

We scored each non-coding GENCODE nORF (*n* = 23,475) and the pure `lncRNA/PT` subset with zero mRNA UTR or CDS overlap (*n* = 6,884) along two continuous coupling metrics: *ϕ*_seq_ ∈ [0, 1], the fraction of exonic nucleotides within 9 nt splice-junction flanks or UCSC 100-vertebrate/30-primate `phastCons` elements;^32^ and *ϕ*_reg_ ∈ [0, 1], a conservation-free regulatory metric defined solely by 9 nt splice-junction flanks and ENCODE ChIP-seq TF/RBP footprints^31^ (Table S1).

Across 10 equal-width decile bins of *ϕ*_seq_ with host-cluster-bootstrapped 95% CIs (1,000 cluster resamples across 14,370 host clusters), AlphaGenome saturation mutagenesis^33^ across 4.85 million single-nucleotide substitutions in the 23,475 non-coding nORFs exhibits a smooth, monotonic increase across all 10 bins (Figure 4a and Table 2): mean AlphaGenome Variant Impact (AVI) Phred rises from 6.61 in [0.0, 0.1] to 15.18 in (0.9, 1.0], and top-decile regulatory impact (Phred ≥ 10) rises from 22.5% [21.9, 23.0] in Bin 1 to 50.1% [48.5, 51.7] in (0.4, 0.5] and 79.7% [78.9, 80.5] in Bin 10. Restricting to the 6,884 pure `lncRNA/PT` ORFs reproduces the same gradient (5.43 → 9.01 →16.28 mean Phred; 14.5% → 38.2% → 75.5% Phred ≥ 10).

**Table 2.** Continuous 10-bin *ϕ*_seq_ gradient across 23,475 non-coding public GENCODE nORFs and 6,884 pure lncRNA/PT ORFs (all canonical-CDS-overlapping ORFs excluded). All 95% CIs are computed by 1,000 × non-parametric bootstrap over connected host transcript clusters (14,370 clusters). ClinVar counts are deduplicated per unique genomic variant (`chr:pos:ref>alt`).

| *ϕ*<sub>seq</sub><br>bin | ORFs<br>*n* | Host<br>clusters | AVI mean<br>Phred [95% CI] | AVI ≥ 10<br>(%) [95% CI] | ΔPrimate<sup>†</sup><br>vs. ctrl [95% CI] | Ribo-seq<br>≥ 2 [95% CI] | Dedup. P/LP (ORF/ctrl)<br>& fold [95% CI] | ClinVar /10 kb<br>[95% CI] |
|---|---|---|---|---|---|---|---|---|
| *All non-coding public GENCODE nORFs (n = 23,475 ORFs in 14,370 clusters; zero CDS overlap):* |  |  |  |  |  |  |  |  |
| [0.0, 0.1] | 8,686 | 6,492 | 6.61 [6.5, 6.7] | 22.5% [21.9, 23.0] | −4.6% [−5.0, −4.1] | 67.3% [66.2, 68.2] | 43/44 (0.98× [0.64, 1.49]) | 0.61 [0.45, 0.82] |
| (0.1, 0.2] | 1,983 | 1,576 | 7.92 [7.7, 8.1] | 31.8% [30.8, 33.0] | −0.9% [−1.8, −0.1] | 61.2% [59.1, 63.1] | 19/28 (0.68× [0.38, 1.22]) | 0.73 [0.47, 1.14] |
| (0.2, 0.3] | 1,670 | 1,361 | 9.04 [8.8, 9.3] | 39.0% [37.4, 40.2] | +4.3% [+3.5, +5.3] | 61.8% [59.2, 64.3] | 53/5 (10.6× [4.24, 26.5]) | 2.91 [2.22, 3.81] |
| (0.3, 0.4] | 1,258 | 1,083 | 9.67 [9.4, 9.9] | 43.7% [42.1, 45.0] | +10.6% [+9.5, +11.7] | 56.4% [53.7, 58.8] | 24/4 (6.00× [2.08, 17.3]) | 1.86 [1.25, 2.78] |
| (0.4, 0.5] | 1,108 | 985 | 10.57 [10.3, 10.8] | 50.1% [48.5, 51.7] | +18.9% [+17.5, +20.5] | 58.7% [56.0, 62.1] | 31/19 (1.63× [0.92, 2.89]) | 2.68 [1.88, 3.81] |
| (0.5, 0.6] | 1,007 | 895 | 11.19 [11.0, 11.5] | 54.0% [52.5, 55.7] | +26.3% [+24.8, +28.0] | 61.5% [58.4, 64.7] | 66/0 (> 66× [≥ 17.9×]) | 7.10 [5.58, 9.04] |
| (0.6, 0.7] | 952 | 839 | 12.08 [11.8, 12.3] | 60.2% [58.6, 62.1] | +38.3% [+36.4, +39.9] | 58.6% [55.6, 61.6] | 78/7 (11.1× [5.14, 24.2]) | 8.33 [6.67, 10.4] |
| (0.7, 0.8] | 913 | 797 | 12.68 [12.4, 13.0] | 63.8% [62.1, 65.5] | +50.4% [+48.1, +52.5] | 58.6% [55.6, 62.1] | 30/13 (2.31× [1.20, 4.42]) | 3.39 [2.37, 4.85] |
| (0.8, 0.9] | 817 | 703 | 12.95 [12.7, 13.3] | 66.4% [64.7, 68.1] | +61.4% [+59.0, +63.5] | 59.1% [55.3, 62.2] | 94/13 (7.23× [4.05, 12.9]) | 12.01 [9.81, 14.7] |
| (0.9, 1.0] | 5,081 | 3,662 | 15.18 [15.0, 15.3] | 79.7% [78.9, 80.5] | +88.0% [+87.0, +89.0] | 66.1% [64.4, 67.3] | 175/11 (15.9× [8.65, 29.3]) | 5.90 [5.09, 6.84] |
| *Pure lncRNA + PT subset (n = 6,884 ORFs in 4,386 clusters; zero mRNA UTR or CDS overlap):* |  |  |  |  |  |  |  |  |
| [0.0, 0.2] | 4,326 | 3,260 | 5.62 [5.5, 5.7] | 15.8% [15.1, 16.5] | −4.2% [−4.9, −3.5] | 69.6% [68.2, 71.0] | 21/49 (0.43× [0.26, 0.71]) | 0.40 [0.26, 0.61] |
| (0.2, 0.4] | 881 | 699 | 7.52 [7.2, 7.9] | 27.9% [25.7, 30.1] | +4.5% [+2.9, +6.1] | 65.1% [61.7, 68.5] | 15/0 (> 15× [≥ 4.1×]) | 1.40 [0.84, 2.32] |
| (0.4, 0.6] | 534 | 462 | 9.48 [9.0, 9.9] | 40.9% [38.2, 43.7] | +19.4% [+16.8, +22.1] | 59.0% [54.6, 63.4] | 38/15 (2.53× [1.39, 4.60]) | 6.40 [4.66, 8.79] |
| (0.6, 0.8] | 395 | 356 | 11.84 [11.2, 12.5] | 53.5% [49.9, 57.1] | +42.6% [+39.4, +45.9] | 52.7% [47.3, 58.0] | 73/14 (5.21× [2.94, 9.24]) | 16.11 [12.8, 20.3] |
| (0.8, 1.0] | 758 | 686 | 15.49 [15.0, 16.0] | 71.6% [69.3, 73.9] | +79.7% [+77.1, +82.2] | 51.6% [47.6, 55.6] | 215/19 (11.3× [7.08, 18.1]) | 38.18 [33.4, 43.6] |

<sup>†</sup>Because *ϕ*<sub>seq</sub> incorporates phastCons coverage, ΔPrimate is coupled to *ϕ*<sub>seq</sub>; along conservation-free *ϕ*<sub>reg</sub> (Table S1), ΔPrimate rises uncoupled from +14.4% [8.7, 20.1] to +28.6% [25.2, 32.0].

**Figure 4.**
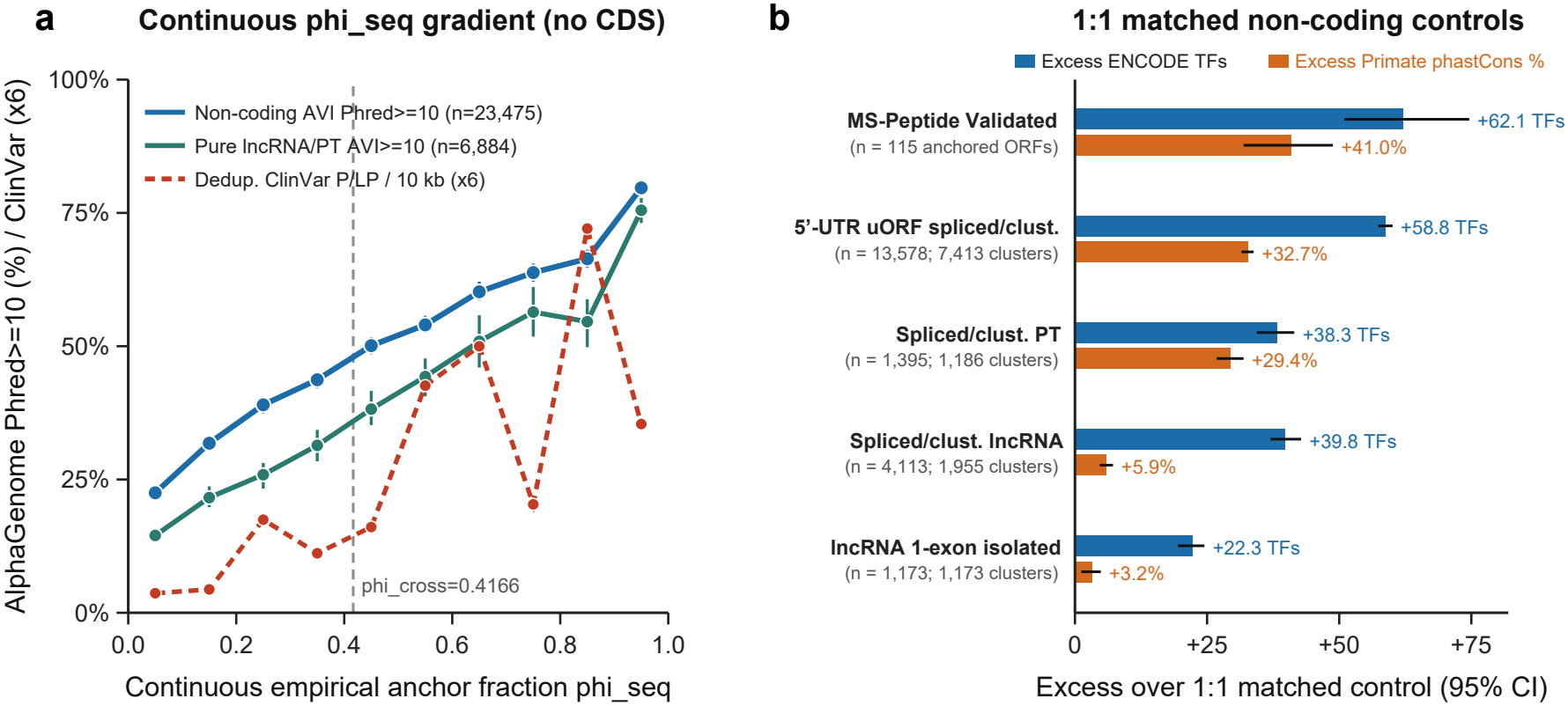
Continuous *ϕ*_seq_ decile gradient across 23,475 non-coding GENCODE nORFs and excess over 1:1 block-matched local non-coding controls. **a**, Across 23,475 non-coding GENCODE nORFs (blue curve, 14,370 host clusters; all canonical-CDS-overlapping ORFs excluded) and 6,884 pure `lncRNA/PT` ORFs (teal curve, zero mRNA UTR/CDS overlap), top-decile AlphaGenome substitutions (Phred ≥ 10) increase monotonically across all 10 bins of *ϕ*_seq_ (22.5% → 79.7% and 14.5% → 75.5%; host-cluster-bootstrapped 95% CIs), alongside deduplicated ClinVar pathogenic density (red dashed curve, scaled × 6; *ϕ*_cross_ = 0.4166 marked). **b**, Excess ENCODE ChIP-seq TFBS clusters per ORF (blue bars) and excess 30-primate `phastCons` coverage (orange bars) over 1:1 exon-block-matched local non-coding controls across non-coding GENCODE classes and mass-spectrometry-validated ORFs.

Two methodological caveats frame Table 2. First, because *ϕ*_seq_ includes `phastCons` elements, excess 30-primate conservation (ΔPrimate) is coupled by construction to *ϕ*_seq_; the uncoupled evolutionary conservation test uses conservation-free *ϕ*_reg_ (Table S1), across which excess 30-primate `phastCons` coverage over 1:1 matched local controls rises from +14.4% [8.7, 20.1] in (0.1, 0.2] to +28.6% [25.2, 32.0] in (0.8, 0.9] (with Phred ≥ 10 rising from 31.5%–39.8% at *ϕ*_reg_ *<* 0.2 to 46.5%– 48.2% at *ϕ*_reg_ ≥ 0.7). Second, because AlphaGenome shares splicing, ChIP-seq, and conservation training tracks with *ϕ*_seq_ and *ϕ*_reg_, orthogonal clinical validation comes from strictly deduplicated per-variant NCBI ClinVar Pathogenic/Likely Pathogenic (P/LP) records^34^ (Table 2). Deduplicated ClinVar P/LP density sits at or below matched controls in Bins 1–2 (0.61 and 0.73 per 10 kb; 0.98× and 0.68×), rises to 1.86–2.91 per 10 kb across *ϕ*_seq_ ∈ (0.2, 0.5] (1.63× to 10.6×), and reaches 3.39–12.01 per 10 kb across *ϕ*_seq_ *>* 0.5 (up to 15.9× [8.65, 29.3] in Bin 10), with pure `lncRNA/PT` ORFs increasing from 0.40 per 10 kb at *ϕ*_seq_ ≤ 0.2 to 38.18 per 10 kb (11.3× [7.08, 18.1]) at *ϕ*_seq_ *>* 0.8.

### Matched genomic, transcript, gnomAD and ClinVar controls

We performed five control analyses across all 28,531 GENCODE nORFs to test whether differences between isolated low-*ϕ* single-exon ORFs and spliced or clustered high-*ϕ* ORFs arise from local genomic neighborhood, host transcription itself, Ribo-seq curation thresholds, overlapping-ORF variant multiplicity, exome-capture depth in `gnomAD`, or canonical host proteins in structural comparisons (Figures 4b and 5; Table 3; Tables S2 and S3).

**Table 3.** Public GENCODE Ribo-seq nORF architecture (*n* = 28,531 ORFs in 17,832 host clusters) with 1:1 block-matched local non-coding controls, host-cluster-bootstrapped 95% CIs, 5.83M-SNV AlphaGenome AVI, and deduplicated ClinVar enrichment. Non-coding GENCODE nORFs (*n* = 23,475 in 14,370 clusters) exclude all 4,902 canonical-CDS-overlapping dual-coding ORFs, listed separately as a positive control.

| GENCODE cohort &<br>architectural class<br>(GRCh38 coordinates) | ORFs *n*<br>(host<br>clusters) | Excess ENCODE<br>TFs vs. 1:1 ctrl<br>[95% CI] | Excess primate<br>phastCons vs. ctrl<br>[95% CI] | AlphaGenome<br>Phred ≥ 10 (%)<br>[95% CI] | Ribo-seq<br>≥ 2 studies<br>[95% CI] | Dedup. ClinVar<br>P/LP variants<br>(ORF / 1:1 ctrl) | ClinVar fold<br>vs. 1:1 ctrl<br>[95% CI] |
|---|---|---|---|---|---|---|---|
| *Non-coding public GENCODE nORFs (n = 23,475 ORFs in 14,370 clusters; zero canonical CDS overlap):* |  |  |  |  |  |  |  |
| Single-exon isolated | 3,560 (3,560) | +26.3 [24.6, 27.8] | +21.3% [19.4, 22.8] | 39.9% [38.6, 41.0] | 75.7% [74.4, 77.2] | 59 (47<sup>*</sup>) / 18 | 3.28× [1.93, 5.56] |
| Multi-exon isolated | 255 (255) | +25.9 [20.8, 30.5] | +16.9% [12.9, 21.5] | 37.5% [33.7, 41.4] | 68.2% [62.4, 73.7] | 7 (1<sup>*</sup>) / 0 | > 7.0× [≥ 1.9×] |
| Single-exon overlapping | 14,782 (9,333) | +50.1 [48.8, 51.3] | +27.4% [26.4, 28.5] | 46.5% [45.7, 47.3] | 64.5% [63.6, 65.3] | 285 (199<sup>*</sup>) / 29 | 9.83× [6.71, 14.4] |
| Multi-exon overlapping | 4,878 (2,600) | +55.8 [53.8, 58.0] | +24.8% [23.4, 26.7] | 46.1% [44.6, 47.9] | 53.3% [51.1, 55.2] | 177 (136<sup>*</sup>) / 61 | 2.90× [2.17, 3.88] |
| All non-coding | 23,475 (14,370) | +47.4 [46.4, 48.6] | +25.8% [25.1, 26.6] | 45.3% [44.5, 45.9] | 63.9% [63.2, 64.6] | 513 (370<sup>*</sup>) / 102 | 5.03× [4.07, 6.22] |
| *Biotype breakdown within non-coding public GENCODE nORFs (1-exon isolated vs. spliced/clustered):* |  |  |  |  |  |  |  |
| lncRNA 1-exon isolated | 1,173 (1,173) | +22.3 [19.5, 24.5] | +3.2% [1.2, 4.9] | 19.9% [18.5, 21.3] | 69.7% [67.2, 72.0] | 23 (12<sup>*</sup>) / 2 | 11.5× [2.71, 48.8] |
| lncRNA spliced/clustered<sup>†</sup> | 4,113 (1,955) | +39.8 [37.0, 42.8] | +5.9% [4.7, 7.2] | 21.4% [20.1, 22.7] | 69.6% [68.0, 71.2] | 106 (86<sup>*</sup>) / 43 | 2.47× [1.73, 3.51] |
| PT 1-exon isolated | 213 (213) | +31.0 [24.9, 38.5] | +20.2% [14.6, 25.8] | 42.2% [37.7, 46.5] | 68.1% [62.4, 73.2] | 4 (4<sup>*</sup>) / 9 | 0.44× [0.14, 1.44] |
| PT spliced/clustered | 1,395 (1,186) | +38.3 [34.4, 41.5] | +29.4% [26.8, 31.9] | 49.8% [47.7, 51.6] | 48.2% [45.4, 51.1] | 165 (84<sup>*</sup>) / 3 | 55.0× [17.6, 172.3] |
| 5′-UTR uORF 1-exon iso. | 1,511 (1,511) | +38.9 [36.7, 41.4] | +32.1% [29.6, 34.7] | 53.2% [51.8, 54.9] | 81.5% [79.7, 83.3] | 14 (13<sup>*</sup>) / 7 | 2.00× [0.81, 4.96] |
| 5′-UTR uORF spliced/clust. | 13,578 (7,413) | +58.8 [57.4, 60.1] | +32.7% [31.5, 33.8] | 53.5% [52.7, 54.3] | 60.2% [59.3, 61.1] | 175 (147<sup>*</sup>) / 34 | 5.15× [3.56, 7.43] |
| 3′-UTR dORF all | 1,492 (1,282) | +3.8 [1.9, 5.9] | +27.1% [24.5, 29.8] | 44.5% [42.7, 46.3] | 73.5% [71.1, 75.8] | 28 (26<sup>*</sup>) / 4 | 7.00× [2.46, 19.9] |
| *Mass-spectrometry peptide-validated subset and canonical-CDS-overlapping positive control:* |  |  |  |  |  |  |  |
| MS-peptide anchored<sup>‡</sup> | 115 (113) | +62.1 [51.0, 74.6] | +41.0% [31.9, 48.8] | 54.8% [47.9, 60.6] | 100% [100, 100] | 31 (12<sup>*</sup>) / 39 | 0.79× [0.50, 1.27] |
| Pos. ctrl: dual-coding CDS | 4,902 (4,050) | +28.4 [26.6, 30.4] | +64.7% [63.4, 66.2] | 74.3% [73.4, 75.1] | 41.9% [40.5, 43.2] | 2,194 (795<sup>*</sup>) / 45 | 48.8× [36.3, 65.5] |
| All public GENCODE | 28,531 (17,832) | +44.2 [43.3, 45.3] | +32.6% [31.8, 33.4] | 50.4% [49.7, 51.0] | 59.9% [59.3, 60.5] | 2,763 (1,182<sup>*</sup>) / 141 | 19.6× [16.6, 23.2] |

<sup>\*</sup>Unique ClinVar P/LP variants annotated with non-coding/UTR/splice consequences.
<sup>†</sup>Comprises 3,772 overlapping + 341 multi-exon isolated lncRNA ORFs (1,173 + 341 = 1,514 total non-overlapping).
<sup>‡</sup>Among 121 MS-validated ORFs, 114 (94.2%) are overlapping/spliced and 104 (86.0%) have *ϕ*<sub>est</sub> ≥ 0.418.

First, compared with 1:1 exon-block-matched local non-coding controls on the same chromosome (±10 kb, 0 bp overlap with any annotated ORF or CDS), the 23,475 non-coding GENCODE nORFs carry 51.4 [50.4, 52.4] ENCODE TFBS clusters versus 4.0 in controls (+47.4 TFs/ORF [+46.4, +48.6]) and 31.2% [30.5, 31.9] 30-primate `phastCons` coverage versus 5.4% in controls (+25.8% [+25.1, +26.6]; Table 3). To separate architectural coupling from transcription per se, we compared spliced and clustered ORFs directly against transcribed, Ribo-seq-translated single-exon isolated ORFs within the exact same RNA biotype. Within transcribed pure `lncRNAs` (*n* = 5,286 in 3,128 clusters, comprising 1,173 single-exon isolated, 341 multi-exon isolated, and 3,772 overlapping ORFs), spliced and clustered `lncRNA ORFs` (*n* = 4,113 in 1,955 clusters) carry 43.8 [41.1, 46.8] ENCODE TFs versus 25.4 [22.5, 27.6] in single-exon isolated `lncRNA ORFs` (+18.4 TFs [+15.0, +21.8]) and +2.7% [+0.6, +4.7] higher excess 30-primate conservation (+5.9% versus +3.2%). Concordant within-biotype excesses hold in processed transcripts (+8.6 ENCODE TFs and +9.2% [+3.1, +15.3] higher excess 30-primate conservation) and in 5′-UTR `uORFs` (62.7 versus 42.5 ENCODE TFs; +20.2 TFs [+17.5, +22.9]).

Second, multi-study Ribo-seq replication (≥ 2 studies) runs opposite to sequence constraint across GENCODE classes, declining from 75.7% [74.4, 77.2] in single-exon isolated ORFs to 68.2% in multi-exon isolated, 64.5% in single-exon overlapping, and 53.3% [51.1, 55.2] in multi-exon overlapping ORFs (Tables 2 and 3). In GENCODE Phase 2 curation,^13^ single-exon isolated ORFs lacked splice-junction or multi-ORF support and were predominantly drawn from the high-stringency primary tier (`gencode_p2_prim`, requiring ≥ 2 Ribo-seq studies), whereas spliced and overlapping ORFs in the comprehensive tier (`gencode_p2_comp`) were retained from single studies despite lower junction-spanning footprint mapping (by contrast, in the unfiltered 271,000-nORF union atlas, multi-catalog replication is higher in spliced than isolated `lncRNA ORFs`, 43.9% versus 31.1%). Moreover, Theorem 1 predicts that *ϕ* reflects constitutive selection on the host DNA/RNA locus rather than constitutive peptide translation.

Third, strict per-variant deduplication of NCBI ClinVar records (`chr:pos:ref>alt`)^12,34^ identifies 513 unique Pathogenic/Likely Pathogenic variants across the 23,475 non-coding GENCODE nORFs (370 annotated with non-coding, UTR, or splice molecular consequences) versus 102 in 1:1 block-matched controls, a 5.03 × [4.07, 6.22] enrichment (Figure 5c and Table 3). Within pure `lncRNA` and PT ORFs (*n* = 6,884), 90.9% (271*/*298) of unique pathogenic variants reside in spliced or clustered transcripts (106 in spliced/clustered `lncRNA`, 2.47 × [1.73, 3.51], and 165 in spliced/clustered PT, 55.0 × [17.6, 172.3]), and within 5′-UTR `uORFs` (*n* = 15,089), 92.6% (175*/*189) reside in spliced or clustered `uORFs` (5.15 × [3.56, 7.43]). In the small mass-spectrometry-validated subset (*n* = 115; 94.2% of 121 MS-validated ORFs are spliced or clustered), ClinVar counts (31 ORF versus 39 control variants, 0.79 × [0.50, 1.27]) reflect housekeeping/ribosomal host neighborhoods whose local controls intersect nearby mendelian coding exons.

**Figure 5.**
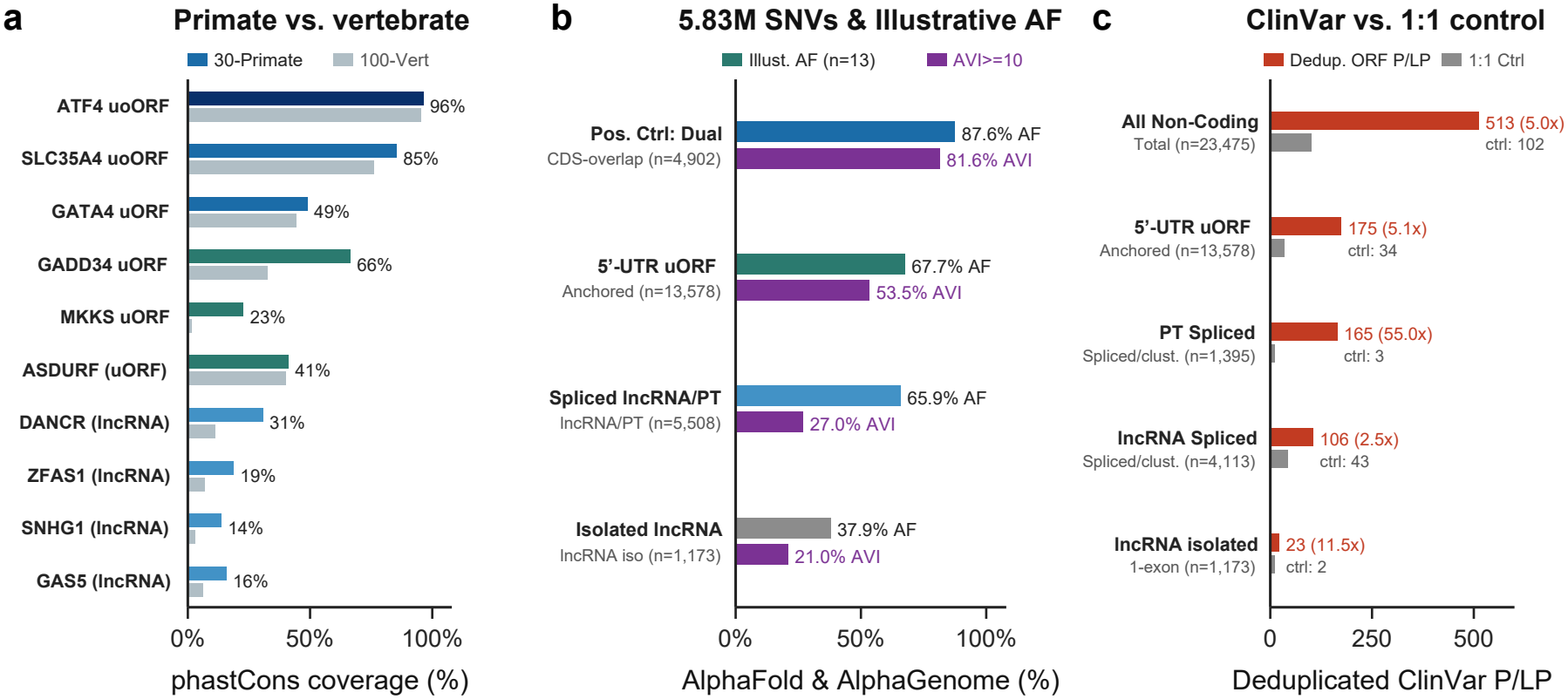
Primate versus vertebrate conservation, 5.83M-SNV AlphaGenome and host-excluded microprotein AlphaFold (*n* = 13), and deduplicated ClinVar enrichment. **a**, UCSC 30-primate conservation (phastCons30way, colored bars) versus 100-vertebrate conservation (`phastCons100way`, gray bars) across 10 landmark human microproteins and regulatory uORFs. **b**, Illustrative host-protein-excluded noncanonical microprotein AlphaFold folding (*n* = 13 microproteins ≤ 203 aa; percentage of residues with pLDDT ≥ 70, top bars) and full-catalog AlphaGenome Variant Impact across all 28,531 GENCODE nORFs (5,830,800 SNVs; percentage with Phred ≥ 10, bottom purple bars; positive-control dual-coding ORFs at top). **c**, Deduplicated per-variant NCBI ClinVar Pathogenic/Likely Pathogenic counts in non-coding GENCODE classes (red bars) versus 1:1 block-matched local non-coding controls (gray bars).

Fourth, restricting polymorphism analysis to uniform whole-genome `gnomAD` v4.1 sequencing (*N* = 76,215 whole genomes, mean AN = 151,837–152,195; Table S2)^35^ removes the tenfold exome-capture sample-size disparity (730,947 exomes versus 76,215 genomes): at uniform AN ≈152,000, ultra-rare variant proportions (AF_genome_ *<* 10^−4^) are flat (90.6%–94.0%), while common polymorphism (AF_genome_ ≥ 10^−3^) trends downward from 5.88% [1.9, 13.2] (5*/*85) in isolated `lncRNA` ORFs to 4.31% [1.4, 9.8] (5*/*116) in spliced `lncRNA ORFs`, 5.21% [1.7, 11.7] (5*/*96) in 5′-UTR `uORFs`, and 2.17% [0.3, 7.6] (2*/*92) in dual-coding `intORFs`, with overlapping CIs at this sample size.

Fifth, across 13 validated noncanonical microprotein-only UniProt entries (≤ 203 aa, excluding all canonical host proteins; Table S3),^36^ AlphaFold confidently folded residues (pLDDT ≥ 70) average 37.9% (mean pLDDT = 66.8, 5.9% confident PAE pairs *<* 5 Å) across *n* = 2 low-*ϕ* condensate peptides (`NBDY` and `CYREN`) versus 65.9% (mean pLDDT = 79.9, 32.4% PAE pairs across *n* = 3 spliced lncRNA microproteins: `STRIT1/DWORF`, `APELA`, and `SMIM26`) and 67.7% (mean pLDDT = 78.4 across *n* = 8 anchored microproteins, including `PIGBOS1`, `SMIM11`, `SMIM12`, and `SMIM20;` Figure 5b).

### Extended 271,000-ORF human atlas and modality attribution

Evaluating the 248,069 `norfDB` entries alongside the 28,531 public GENCODE nORFs across the 271,000-nORF extended human atlas (75,873 union clusters; Table S4) confirms a consistent architectural landscape: 16.61% (45,003) single-exon isolated, 1.70% (4,618) multi-exon isolated, 55.29% (149,829) single-exon overlapping, and 26.40% (71,550) multi-exon overlapping. In the shared union graph, 75.46% [75.23, 75.69] (203,726*/*271,000) have *ϕ*_est_ ≥ 0.418 (62.04% [61.26, 62.86] spliced or overlapping within the 17,832 GENCODE-only clusters and 85.81% [85.58, 86.09] within `norfDB`-only clusters). Across 18,495 SNVs in a 44-ORF base-resolution benchmark scored across all 18 AlphaGenome regulatory modalities (Table S3),^33^ SHAP attributions show distinct coupling modes by class: pure `lncRNA ORFs` are primarily coupled through chromatin and transcription initiation (`ChIP-TF/Histone/PRO-cap` = 0.081–0.100) and `RNA-seq` expression (2.5 × higher in spliced than isolated lncRNA ORFs), 5′-UTR `uORFs` are co-coupled through splicing (0.195, 12 × higher than spliced `lncRNA` ORFs) and translation initiation/termination context (0.277), and dual-coding `intORFs` are dominated by coding consequence (0.459).

## Discussion

Our population-genetic model and genome-wide human analyses show how a small-*N*_*e*_ mammalian genome can simultaneously support rapid *de novo* peptide turnover^4,6,8–11^ and long-term preservation of conditionally active microproteins and peptideins.^5,12–14,23^ Retention does not require a sharp phase transition at an arbitrary neutrality threshold. Instead, it is governed continuously by two measurable quantities: the fraction *ϕ* of an ORF’s inactivating mutational target coupled to constitutively constrained host-RNA features (Theorem 1) and the mean duration *D* of selective deployment episodes (Theorem 2).

Isolated, single-exon non-coding ORFs (*ϕ* → 0) evolve on the *N*_*e*_-limited genetic drift branch, where short survival horizons (~ 2.3–8.6 kyr across 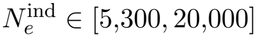 at *D* = 1) allow nascent peptides to be sampled and lost without imposing a lasting mutational burden. Multi-generation selective episodes (*D* ≫ 1) extend unanchored persistence linearly across millennial timescales (*T*_off,max_ ∝ *D*), whereas incorporation into spliced transcripts, dense TF/RBP regulatory footprints, or mRNA untranslated regions shifts *ϕ* across *ϕ*_cross_ = 0.4166 onto the mutational-erasure ceiling.

Although we test this framework across the human noncanonical translatome, the underlying dynamics apply broadly across small-*N*_*e*_ vertebrate genomes. First, equations (2)–(5) depend only on an element’s mutational target size, deployment schedule, and shared constraint fraction *ϕ*, not on translation itself. The same drift-to-erasure crossover therefore governs the evolutionary retention of any conditionally deployed genomic element—including stress-inducible enhancers, alternative or cryptic splice exons, transposable-element-derived regulatory modules, and non-coding RNA structural motifs—explaining why latent regulatory elements so frequently co-opt constitutively constrained promoters, splice junctions, and UTRs. Second, our deconvolution of transcriptional buffering (equation (6) and Figure 3) carries a general methodological lesson for functional genomics across species: stratifying genes or regulatory elements by acute perturbation fold-change (*f*_DE_) systematically inverts evolutionary constraint because essential loci buffer acute fluctuations, whereas state-occupancy breadth (*f*_occ_) recovers the true selection gradient. Third, for human medical and population genetics, this framework explains why 90.9% of deduplicated ClinVar pathogenic variants in pure `lncRNA/PT` reading frames fall in spliced or multi-ORF transcripts despite no increase in basal multi-study Ribo-seq detection. In practice, coupling fraction *ϕ* provides a quantitative prior for non-coding variant interpretation across mendelian, neuropsychiatric, and cancer cohorts,^12,21,22^ for prioritizing noncanonical therapeutic targets,^6,23^ and for separating germline-tolerized high-*ϕ* microproteins from tumor-restricted HLA neoantigens in low-*ϕ* non-coding transcripts.^18,19,37^

Several caveats should be kept in mind when interpreting these results. First, our single-locus and two-stream Poisson fixation models treat conditional and constitutively coupled mutations under additive log-fitness selection in panmictic or effective-size-calibrated populations; linked background selection, Hill–Robertson interference among tightly clustered exons, and non-stationary recent human demographic expansions can broaden transition widths around the diffusion baseline. Second, while conservation-free regulatory coupling (*ϕ*_reg_) eliminates sequence-conservation circularity when testing primate `phastCons` excess, current ENCODE ChIP-seq and Ribo-seq compendia remain incomplete across rare developmental, tissue-resident, and pathogen-stimulated human cell states, making empirical *ϕ*_reg_ and *f*_occ_ conservative lower bounds. Third, although whole-genome `gnomAD v4.1` (*N* = 76,215 genomes) removes exome-capture depth bias, allele-frequency differences among individual short single-exon non-coding reading frames remain power-limited at current whole-genome sample sizes and will sharpen as biobank-scale whole-genome cohorts surpass 10^6^ individuals. Finally, separating cis-regulatory host-RNA disruption from trans-acting microprotein loss of function at individual ClinVar loci will require base-editing or start-codon perturbation experiments that preserve host RNA splicing and structure.

## Methods

### Population-genetic diffusion model and Wright–Fisher forward simulations

Complete mathematical statements and step-by-step proofs of Lemma 1 (baseline recurrence ceiling for an unanchored conditional locus), Theorem 1 (continuous pleiotropic regime crossover), Theorem 2 (multi-generation Markovian bout persistence), and Theorem 3 (gene-expression buffering sign reversal) are provided in Note S1. For an ORF of coding length *l* nucleotides and inactivating target fraction *k* mutating unidirectionally at rate *U* = *lµk* per generation in a diploid population of effective individual size 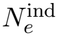 (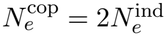 gene copies), inactivating mutations are partitioned into a conditional-only stream of rate (1 − *ϕ*)*U* experiencing time-averaged selection 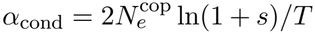 and a host-RNA-coupled stream of rate *ϕU* experiencing total selection *α*_cond_ + *α*_host_ under Kimura’s semidominant fixation kernel *ω*(*α*) = *α/*(*e*^*α*^ − 1).^1,2,26^

In the diffusion scaling limit at horizon *H* = 3*/U* generations, intact-allele survival under Poisson substitution flux *Uω*(*α*) depends solely on 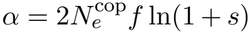: solving exp[−3*ω*(*α*_50_)] = 0.50 gives *ω*(*α*_50_) = (ln 2)*/*3 ≈ 0.231049, exact root *α*_50_ = 2.4521, and analytical 50%-retention ratio 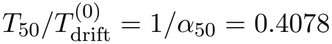 whenever 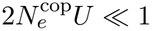 and *s* ≪ 1. Forward-time Wright–Fisher simulations (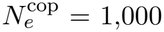, *H* = 3*/U* = 60,000 generations, *U* = 5 × 10^−5^, *s* = 0.05, 300 independent populations per cell across 40 grid cells spanning *D* ∈ {1, 10, 50, 150, 400} and 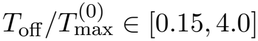, total 12,000 simulated populations) yielded an empirical 50%-retention ratio of 0.400±0.004, matching the analytical scale-invariant ratio within ~ 1.9%. Table 1 reports both uncalibrated analytical generations and calibrated human horizons across 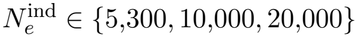,^27^ *µ* = 1.2×10^−8^,^28^ generation interval 26.9 yr,^29^ *l* ∈ {63, 150} nt, *k* ∈ {0.15, 0.30}, and *α*_ref_ ∈ {0.5, 1.0, 2.0}.

### Public GENCODE nORF cohorts, extended human atlas, and 1:1 matched controls

Primary human analyses were conducted on all 28,531 public GENCODE Phase 1/2 Ribo-seq nORFs mapped to GRCh38 (17,832 connected host transcript clusters^13,14^). Connected host clusters were constructed as connected components of overlapping transcript/ORF intervals on the same strand. Before statistical testing, all 4,902 ORFs sharing any exonic overlap with canonical GENCODE CDS exons (2,542 `intORFs`, 2,128 `uoORFs`, and 232 `doORFs` across 4,050 clusters) were separated as a held-out positive control (alongside 154 unannotated phase-1 peptide entries), leaving 23,475 strictly non-coding GENCODE nORFs (14,370 host clusters) and a stringently non-mRNA subset of 6,884 pure `lncRNA` and processed-transcript (`PT`) ORFs (4,386 clusters). Independent union-atlas corroboration combined the 28,531 GENCODE nORFs with 248,069 `norfDB` entries^6,12,21,22^ (271,000 unique union nORFs across 75,873 clusters; Table S4). For each of the 28,531 GENCODE nORFs, a 1:1 exon-block-matched local non-coding control preserving exact exon count, exon block lengths, and intron lengths was placed at ± 10 kb on the same chromosome with 0 bp overlap with any annotated ORF or canonical CDS exon.

### Evolutionary conservation, ENCODE footprints, ClinVar deduplication, and whole-genome gnomAD v4.1

UCSC `hg38` tables for ENCODE Clustered ChIP-seq TFBS (`encRegTfbsClustered.txt.gz`, 10,544,279 clusters),^31^ 100-vertebrate conserved elements (`phastConsElements100way.txt.gz`, 9,994,186 elements),^32^ 30-primate conserved elements (`phastConsElements30way.txt.gz`, 2,889,191 elements), basewise `phyloP` tracks,^30^ and the NCBI ClinVar GRCh38 VCF (`clinvar.vcf.gz`, 4,616,247 records)^34^ were intersected against the BED12 exon blocks of all 28,531 GENCODE nORFs and their 28,531 matched local controls. Nucleotide coupling *ϕ*_seq_ was computed as the fraction of exonic ORF bases within 9 nt of an annotated splice site or overlapped by `phastCons100way/30way` elements; conservation-free regulatory coupling *ϕ*_reg_ was computed solely from 9 nt splice-junction flanks and ENCODE ChIP-seq footprints without any conservation input (Table S1). ClinVar Pathogenic and Likely Pathogenic variants were deduplicated strictly by unique genomic coordinate and allele (`chr:pos:ref>alt`) within every cohort and bin. Human polymorphism allele-frequency spectra were queried from the `gnomAD v4.1` GraphQL API^35^ restricted strictly to uniform whole-genome sequencing (*N* = 76,215 genomes, mean AN = 151,837–152,195; Table S2). Expression-buffering analyses used *n* = 3,734 *Drosophila melanogaster* loci across 84 Expression Atlas perturbation contrasts (`phyloP124way`), *n* = 17,201 human Ribo-seq ORFs in 7,380 host genes across GTEx/ENCODE occupancy profiles (phyloP100way), and *n* = 18,030 active non-coding human GENCODE Ribo-seq ORFs (≥ 3 ENCODE ChIP-seq peaks).

### AlphaGenome saturation mutagenesis and AlphaFold microprotein structural analysis

In silico single-nucleotide saturation mutagenesis across all 28,531 GENCODE Ribo-seq nORFs (15,462 merged genomic windows ≤ 1,000 bp, 5,830,800 single-nucleotide substitutions, including 4.85 million substitutions across the 23,475 strictly non-coding nORFs) was performed via the AlphaGenome Atlas gRPC API,^33^ recording per-variant AlphaGenome Variant Impact (AVI) Phred scores, top-decile proportions (Phred ≥ 10), and 18-modality SHAP feature attributions across a 44-ORF (18,495-SNV) benchmark (Table S3). AlphaFold monomer structures and Predicted Aligned Error (PAE) matrices^36^ were evaluated across 13 UniProt-accessioned human noncanonical microproteins (≤ 203 aa) after excluding all canonical host proteins (Table S3).

### Statistical analysis

No statistical method was used to predetermine sample size; all 28,531 publicly available GENCODE human Ribo-seq nORFs were included, and canonical-CDS-overlapping ORFs (*n* = 4,902) were excluded from non-coding tests prior to hypothesis evaluation. Sample sizes (*n* ORFs and connected host clusters) are reported in every table and figure legend. To account for non-independence among overlapping or co-hosted ORFs, all 95% confidence intervals (CIs) on genomic, conservation, AlphaGenome, Ribo-seq replication, and ClinVar metrics were estimated via 1,000 × non-parametric cluster bootstrap resampling over connected host transcript clusters (14,370 non-coding clusters; 17,832 total clusters). Rank correlations were evaluated by two-sided Spearman’s *ρ* with exact *P* values reported in the text.

## Data access

All primary empirical analyses use publicly available GRCh38 human and *Drosophila melanogaster* genomic datasets: GENCODE Phase 1/2 human Ribo-seq nORFs (*n* = 28,531, https://www.gencodegenes.org/pages/riboseq_orfs/), UCSC hg38 100-vertebrate and 30-primate `phastCons/phyloP` tracks, ENCODE Clustered ChIP-seq TFBS (`encRegTfbsClustered`), `gnomAD v4.1` whole-genome variation (*N* = 76,215 genomes, https://gnomad.broadinstitute.org/), NCBI ClinVar GRCh38 (https://ftp.ncbi.nlm.nih.gov/pub/clinvar/vcf_GRCh38/), AlphaGenome Variant Impact saturation mutagenesis scores (5,830,800 SNVs via the AlphaGenome Atlas gRPC API), AlphaFold Protein Structure Database (https://alphafold.ebi.ac.uk/), and EMBL-EBI Expression Atlas *D. melanogaster* perturbation contrasts. All processed GENCODE nORF coordinates, 1:1 matched local control tables, continuous *ϕ*_seq_ and *ϕ*_reg_ decile summaries, AlphaGenome saturation mutagenesis scores, deduplicated ClinVar variant tables, whole-genome `gnomAD v4.1` summaries, host-excluded microprotein AlphaFold summaries, 271,000-nORF union-atlas summary tables, and all simulation and analysis scripts (`long_memory_simulator.py, run_alphagenome_all_28531_gencode.py, run_referee_revisions_suite.py, check_gnomad_genomes_only.py`, and `make_paper2_figures.py`) are publicly available under the MIT License at GitHub (https://github.com/PrabakaranLab/pleiotropic-coupling-dark-genome) and as Supplemental Code, and will be archived on Zenodo with a permanent DOI upon publication.

## Acknowledgments

This work was supported by institutional research resources at Northeastern University.

## Author contributions

S.P. conceived the study, derived the analytical population-genetic models, implemented the forward Wright–Fisher simulations, conducted the genome-wide bioinformatic, AlphaGenome, gnomAD, AlphaFold, and ClinVar analyses, generated the figures, and wrote the manuscript.

## Supplemental material

Supplemental Material (Supplemental Note S1 and Supplemental Tables S1–S4) is available online.

